# DNA-PK–Akt Signaling Governs Epithelial Cell Fate During Multiciliogenesis

**DOI:** 10.64898/2026.12.24.776641

**Authors:** Lalit K. Gautam, Erik J. Quiroz, Brett J. Wineinger, Jason E. Babcock, Beck E. Fitzpatrick, Amy L. Ryan

## Abstract

Mucociliary clearance is a central defense mechanism of the airway epithelium, and its disruption contributes to the pathogenesis of chronic airway diseases, including chronic obstructive pulmonary disease, cystic fibrosis, and asthma. Multiciliated cells (MCCs) are essential for effective mucociliary transport, and the transcriptional co-activator Multicilin (MCIDAS) drives MCC differentiation through formation of the EDM (E2F4, DP1, and Multicilin) complex. However, we have recently demonstrated that MCIDAS alone is insufficient to induce multiciliogenesis across all epithelial contexts. Here, we established a primary human airway basal stem cell model with inducible MCIDAS expression to dissect how MCIDAS integrates with Notch signaling to regulate MCC fate. In this model, transcriptomic profiling revealed that robust activation of core ciliogenesis genes, including FOXJ1, CCDC20B, and DRC1, occurred only when MCIDAS induction was paired with Notch inhibition. Pathway enrichment analysis further identified changes in PI3K-Akt signaling associated with Notch inhibition, suggesting a role for this pathway in MCC differentiation. Functional studies demonstrated that Akt activity, downstream of the DNA damage response kinase, DNA-PK, is critical for differentiation from club cells to multiciliated cells. Inhibition of either DNA-PK or Akt prevented SAS-6 upregulation and its association with pericentrin (PCNT) during centriole biogenesis, while simultaneously increasing nuclear FOXA2 localization and SCGB1A1 transcript levels, resulting in impaired differentiation beyond the club cell stage. Importantly, this differentiation block was reversible through Akt activation. Collectively, these findings identify DNA-PK-Akt signaling as a critical regulator of club cell progression during multiciliogenesis, coordinating basal body formation with the transition from club cell identity toward multiciliated cell differentiation.

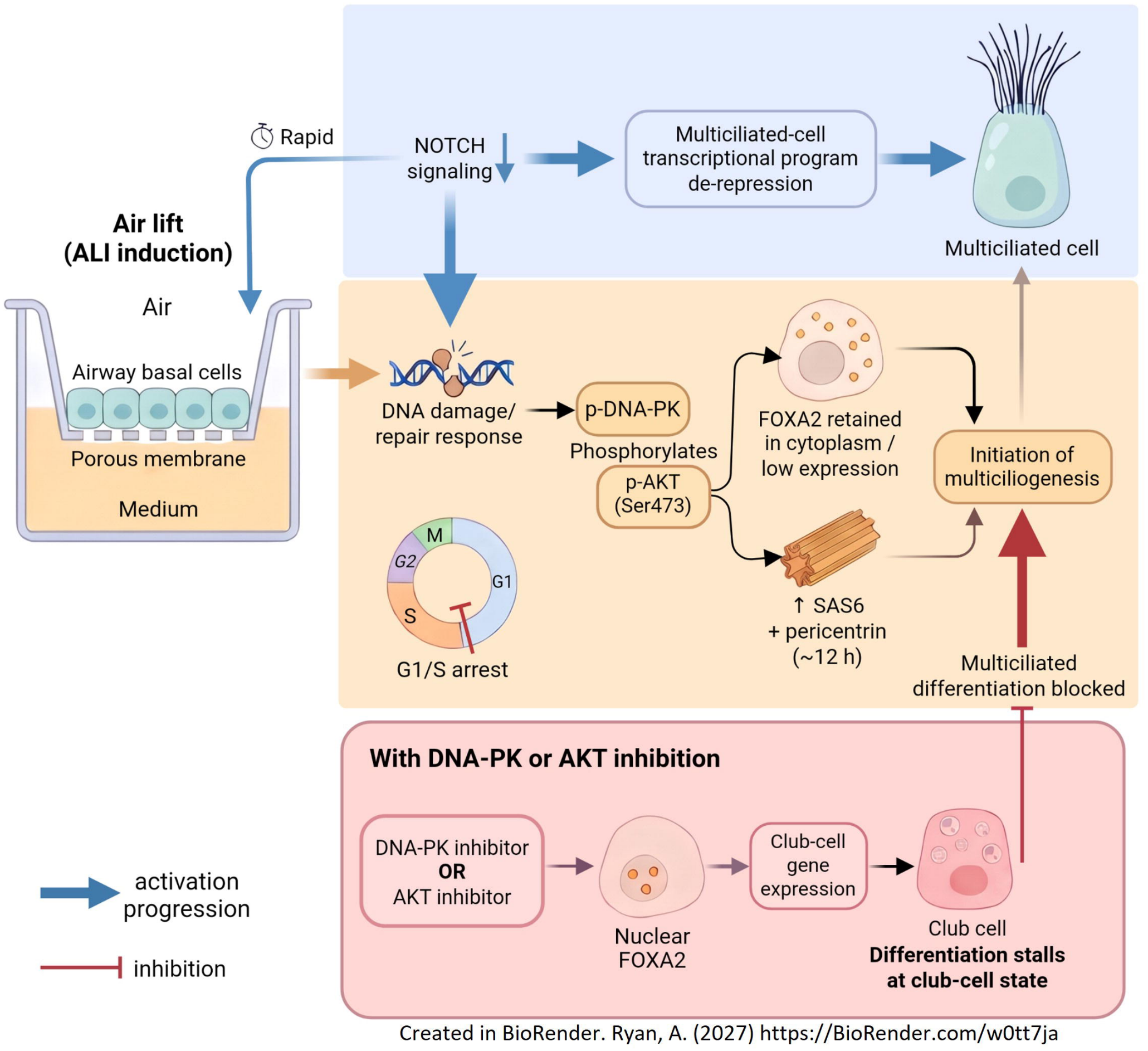

## INTRODUCTION

Mucociliary transport (MCT) is essential for airway homeostasis, functioning as a critical defense mechanism to removes inhaled pathogens and environmental particulates through coordinated beating of motile cilia on specialized multiciliated cells (MCCs) (1, 2). Loss of MCC integrity contributes to recurrent infection, chronic inflammation, and progressive airway remodeling, features common to diseases including primary ciliary dyskinesia (PCD), cystic fibrosis (CF), chronic obstructive pulmonary disease (COPD), and asthma (3–5). Aging and repeated epithelial injury can similarly reduce MCC abundance, promoting epithelial remodeling programs that preserve barrier integrity while compromising mucociliary function (6). Restoring MCC populations represents a promising regenerative strategy, yet the mechanisms governing airway epithelial cell fate decisions remain incompletely understood.

The airway epithelium is maintained by basal stem cells (BCs) that generate intermediate secretory progenitors, referred to as club cells, which subsequently adopt either multiciliated or mucus-producing secretory fates (7). The balance between these lineages is critical for airway function. Excessive differentiation toward goblet cells contributes to mucus hypersecretion and airway obstruction (8), whereas inadequate generation of multiciliated cells impairs MCT (9). Despite advances in defining the transcriptional programs of epithelial differentiation, how upstream signaling pathways coordinate lineage commitment and progression remains unclear. Notch signaling is a known central regulator of these decisions. Elevated Notch activity promotes secretory differentiation, whereas Notch inhibition permits commitment to the multiciliated lineage (10–12). Yet Notch activity alone does not fully explain how multiciliated fate is established. Notch suppression establishes a permissive environment for multiciliogenesis, but the mechanisms coupling lineage progression to the extensive cellular remodeling required for multiciliated cell differentiation remain poorly defined.

Once multiciliated fate is initiated, cells undergo a highly specialized differentiation program driven by the transcriptional co-activator Multicilin (encoded by gene, MCIDAS). In complex with E2F4/5-DP1, MCIDAS activates gene networks required for centriole amplification and motile ciliogenesis (13–15). However, MCIDAS expression alone is insufficient to induce multiciliated differentiation in all cellular contexts. For example, ectopic MCIDAS expression in mouse embryonic fibroblasts induces only limited centriole amplification unless supplemented with additional transcriptional activation mechanisms (14). These observations suggest that successful execution of the multiciliated program requires signaling and cellular states beyond MCIDAS expression itself. Thus, a major unresolved question is how permissive signaling environments are established during the transition from BC to club cell progenitor to multiciliated precursor.

Emerging evidence suggests that this transition is accompanied by substantial cellular stress. Early multiciliogenesis requires cell-cycle withdrawal, extensive centriole biogenesis, large-scale chromatin remodeling, and activation of DNA damage response pathways associated with replication-like stress (16, 17). These events imply a need for signaling networks capable of integrating stress responses with developmental cell fate programs. Akt signaling is a particularly attractive candidate because of its established roles in coordinating cellular survival, stress adaptation, metabolism, and differentiation (18, 19). However, whether Akt activity functions during airway epithelial fate specification, the temporal window in which it acts, and the upstream mechanisms regulating its activation during multiciliogenesis remain unknown.

In this study, we used primary human bronchial epithelial BCs transduced with inducible MCIDAS expression to define signaling mechanisms controlling airway epithelial fate decisions. Transcriptomic and functional studies revealed that robust multiciliated differentiation required both MCIDAS expression and Notch inhibition, identifying DNA-dependent protein kinase (DNA-PK)-Akt signaling as a critical pathway acting downstream of Notch suppression, regulating centriole amplification and Forkhead box protein A2 (FOXA2) nuclear translocation. Our findings establish DNA-PK-Akt signaling as a key regulator of airway epithelial fate determination and define the temporal stage during multiciliogenesis at which Akt activity becomes essential for successful differentiation.

## RESULTS

### Notch inhibition establishes a permissive transcriptional environment for MCIDAS-driven multiciliogenesis

To determine how Notch inhibition regulates MCIDAS-dependent multiciliated cell differentiation we isolated BCs from 4 healthy independent biological donor lungs and transduced them with a self-inducible single lentiviral vector containing doxycycline inducible MCIDAS (**Supplemental Figure S1A**). Because apical air exposure in conventional air-liquid interface (ALI) cultures rapidly suppresses Notch signaling, we established a submerged airway epithelial differentiation model to examine the early transcriptional events associated with Notch inhibition and MCIDAS activation. Four experimental conditions were established: 1) vehicle control (“Control”), 2) γ-secretase-mediated Notch inhibition using DAPT (5 μM; “Notch-i”), 3) doxycycline-inducible MCIDAS expression (2 μg/mL doxycycline; “MCIDAS”), and 4) combined Notch inhibition and MCIDAS induction (“Both” or “MCC-permissive”) (**Fig. 1A**).

**Figure 1.**
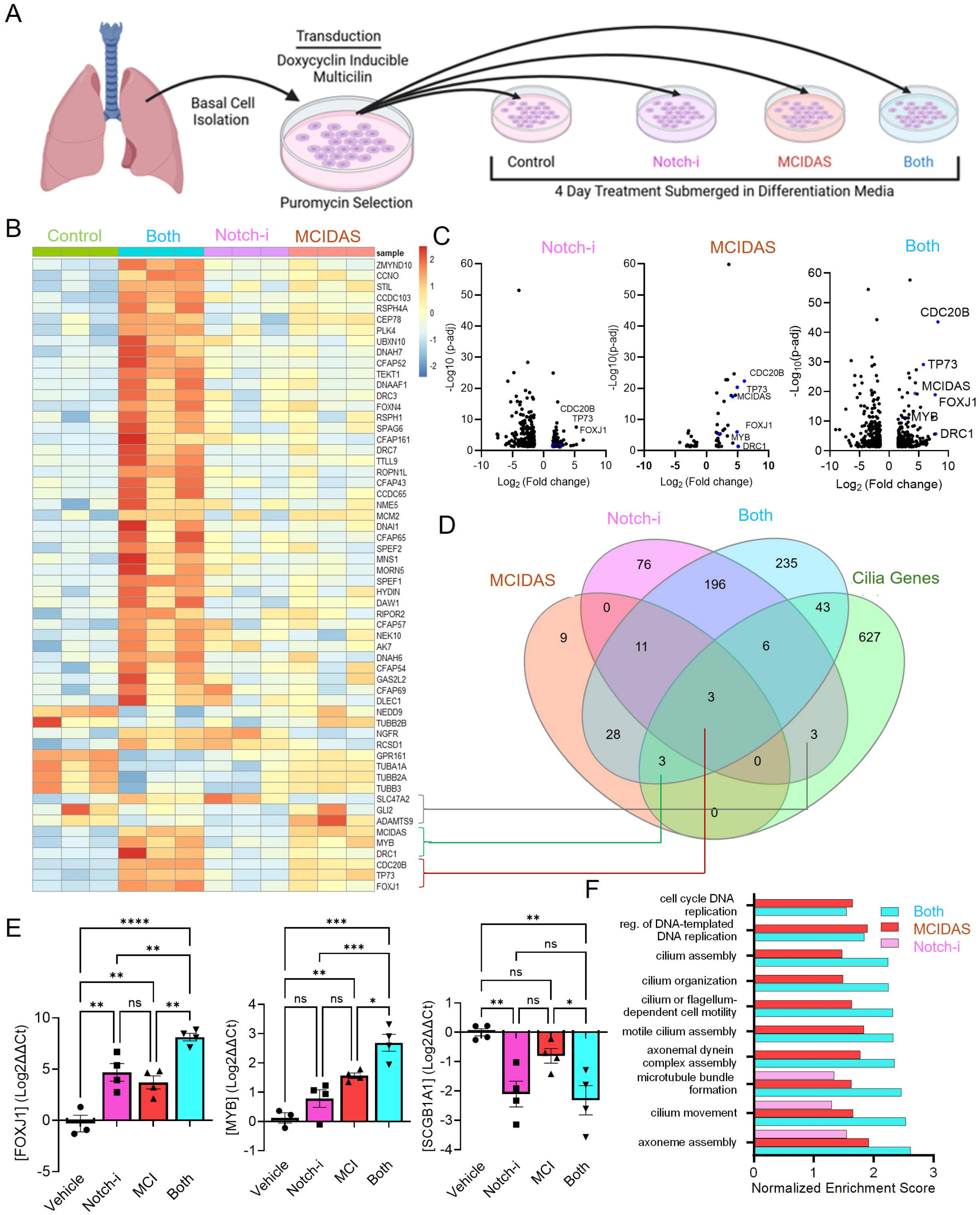
Notch inhibition establishes a permissive transcriptional environment for MCIDAS-driven multiciliogenesis. **A**) Schematic representing the experimental approach. **B**) Heatmap showing supervised clustering of RNA sequencing data for ciliogenesis specific genes comparing the non-induced BCs with MCIDAS induced (MCI) Notch Inhibited (Notch-i) and combination of both (Both), **C**) Volcano plots of DEGs (Log_2_ Fold change ≥1.5) from Notch inhibited, MCIDAS induced and both together groups, **D**) Venn diagram showing differentially expressed genes in BCs with MCIDAS induction NOTCH inhibition and both together and known ciliogenesis genes (**Supplemental Table S3)**; Key cilia genes subsets from all groups, Notch only, MCIDAS only and both together are highlighted. **E**) q-RT-PCR showing expression of *MCIDAS* and *FOXJ1* from all three condition as compared to control (vehicle). *RPLP0* was used as internal control. Data is expressed as mean ± SEM from ≥ 4 biological replicates for each strain and one-way ANOVA was performed for comparative analysis: *p < 0.05, ** p < 0.01, *** p < 0.001, **** p < 0.0001. **F**) Biological process predicted from Gene ontology (GO) analysis for significant DEGs from samples with Notch-i, MCI, and Both. See also **Supplemental Figure S1**.

Following four days of differentiation, bulk RNA sequencing (RNA-seq) was performed using cells from three independent BC donors across all four experimental conditions (**Fig. 1B–F** and **Supplementary Fig. S1B-C**). To characterize the transcriptional responses associated with MCC differentiation, differentially expressed genes (DEGs) were compared with a published MCC-associated transcriptional signature (20). Analysis of the top 54 cilia-associated DEGs revealed distinct transcriptional programs induced by Notch inhibition and MCIDAS activation (**Fig. 1B**). Notch inhibition altered the expression of genes associated with epithelial differentiation and ciliary regulation, including increased expression of NGFR, RCDSD1, GLI2, and SLC47A2 and reduced expression of TUBA1A, TUBB2A, TUBB3, and GPR161. In contrast, MCIDAS induction increased expression of established multiciliogenesis-associated regulators and structural components, including MYB, DRC1, CDC20B, TP73, and FOXJ1. These findings indicate that Notch inhibition and MCIDAS induction elicit distinct transcriptional responses during early airway epithelial differentiation (**Supplementary Fig. S1D)**. Neither Notch inhibition nor MCIDAS induction alone was sufficient to broadly activate the MCC-associated transcriptional program within four days. In contrast, combined Notch inhibition and MCIDAS induction produced a more extensive transcriptional response involving genes associated with MCC specification and differentiation (**Fig. 1B–D**). Comparison of significant DEGs with the published MCC transcriptional signature identified 55 cilia-associated genes uniquely upregulated in the combined MCC-permissive condition, compared with nine following Notch inhibition alone and six following MCIDAS induction alone (**Fig. 1D**). Although these genes represent a subset of the mature MCC transcriptional signature, their preferential induction under combined treatment supports a cooperative role for Notch inhibition and MCIDAS activation in initiating the multiciliogenesis program. These findings suggest that Notch suppression establishes a transcriptional environment that facilitates MCIDAS-dependent activation of MCC-associated genes.

We next validated selected transcriptional changes by quantitative RT-PCR (**Fig. 1E** and **Supplementary Fig. S1B**). MCIDAS expression was driven by the inducible lentiviral construct, while endogenous multiciliogenesis regulators, including MYB and FOXJ1, were significantly upregulated only under combined Notch inhibition and MCIDAS induction. Conversely, expression of the club cell marker SCGB1A1 was significantly reduced following Notch inhibition, consistent with suppression of secretory lineage-associated gene expression under these conditions (**Fig. 1E**). To further define the pathways associated with these transcriptional changes, Gene Ontology pathway enrichment analyses were performed on all DEGs (**Fig. 1F**). MCIDAS induction enriched pathways associated with cell-cycle regulation, cilium organization, axoneme assembly, and ciliary function, with greater enrichment observed under combined Notch inhibition and MCIDAS induction. Notch inhibition alone was associated with enrichment of pathways related to microtubule organization, ciliary motility, and axonemal structure. Together, these findings demonstrate that Notch inhibition and MCIDAS induction regulate complementary transcriptional programs and establish the submerged differentiation model as a platform for investigating signaling mechanisms associated with early MCC fate specification

### Notch inhibition and MCIDAS induction cooperatively regulate PI3K-Akt signaling

Having established that Notch inhibition and MCIDAS induction cooperatively promote MCC-associated transcriptional changes, we next sought to identify signaling pathways associated with this response. KEGG pathway enrichment analyses on all significant DEGs revealed that Notch inhibition, both alone and in combination with MCIDAS induction, was associated with a broad network of signaling pathways, including PI3K-Akt, IL-17, and TNF signaling, as well as focal adhesion, extracellular matrix (ECM)-receptor interaction, and AGE-RAGE signaling (**Supplemental Fig S1E**). These findings suggest that Notch inhibition is accompanied by changes in inflammatory, extracellular matrix-associated, and intracellular signaling programs during early airway epithelial differentiation. Among these pathways, PI3K-Akt signaling emerged as a consistent feature of the Notch-inhibited state (**Fig. 2B-C** and **Supplemental Fig. S2**). Given its established role in integrating extracellular cues with cell survival, stress responses, and differentiation programs (21–23), we prioritized PI3K-Akt signaling for further investigation.

**Figure 2.**
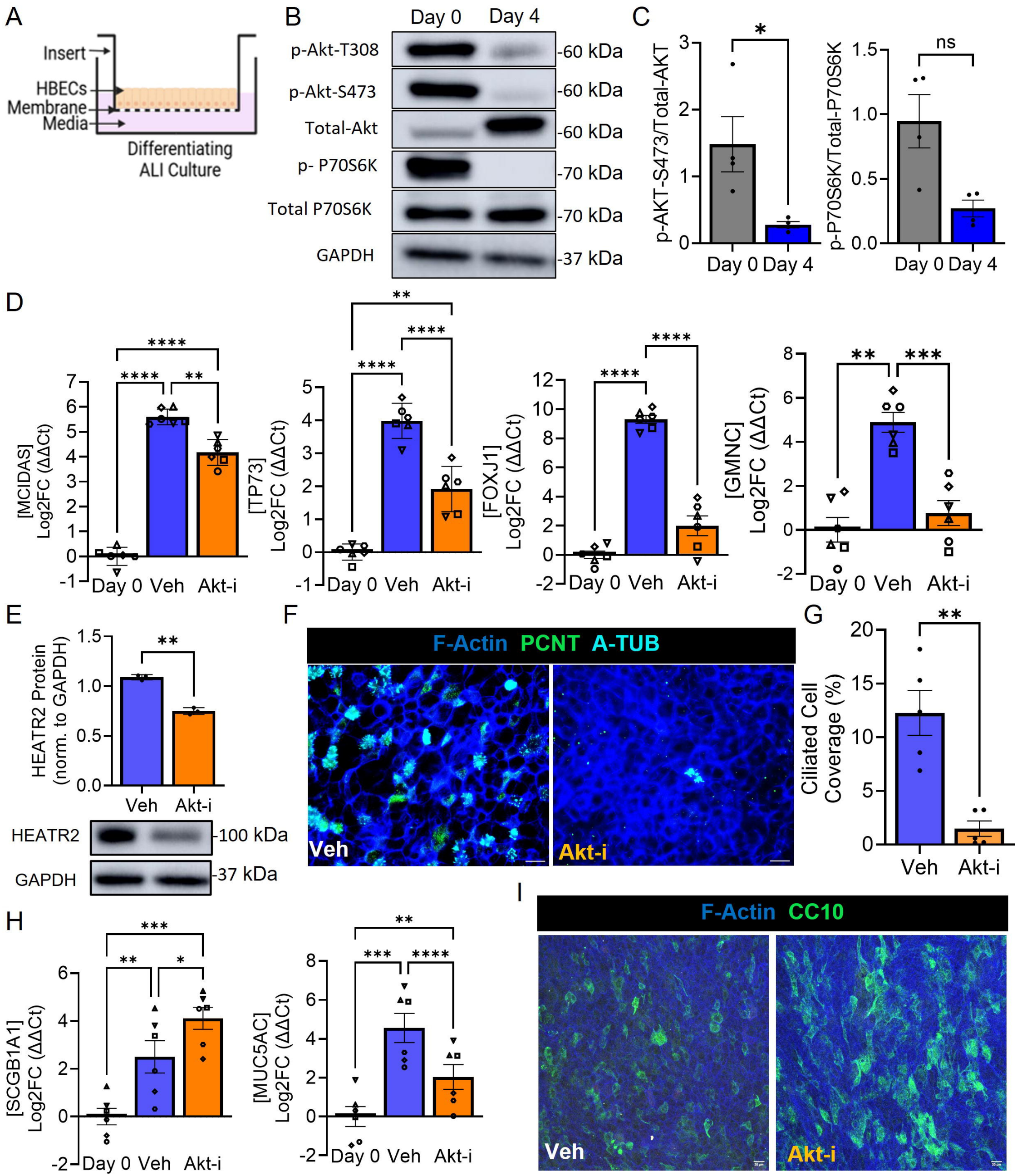
Akt signaling is dynamically regulated and required for early multiciliated cell differentiation. **A**) Schematic diagram showing the ALI culture model. **B-C**) Representative western blot showing the effect of Notch Inhibition on Akt phosphorylation and P70S6K by air when differentiated in ALI culture system (**B**) and quantitation of blots (**C**). **D**) qRT PCR showing expression of ciliogenesis and cell proliferation marker in response to Notch inhibition by ALI and Akt inhibition for 4 days. **E**) Quantification and representative image of western blot for HEATR2 expression in BCs in presence and absence of Akt inhibition in ALI culture. **F**) *En face* immunofluorescence (IF) staining ciliated cell markers pericentrin (PCNT) and acetylated α-tubulin (ATUB) in 4-day ALI culture the presence and absence of Akt inhibitor; scale bar - 20 µm. **G**) Quantification of ciliated area (%) from IF images shown in (**F**). (H) qRT-PCR for club and secretory cell marker gene expression from BCs treated with Akt inhibitor in the ALI culture. **I**) IF staining club cell marker, CC10, in 4-day ALI culture the presence and absence of Akt inhibitor; scale bar represents 20µm. Data represents mean ± SEM of 3 technical replicates from 4 biological replicates for each of 4 donors was analyzed using one-way ANOVA (**D, I**), *p < 0.05, **p < 0.01, ***p < 0.001, ****p < 0.0001, ns= non-significant.

In parallel, we performed a phospho-kinase array profiling 1,318 proteins spanning a broad range of cellular signaling pathways using pooled triplicate samples from each experimental condition. To identify cooperative signaling effects, synergy scores were calculated, where values greater than 1 or less than −1 indicated combined effects of Notch inhibition and MCIDAS induction that exceeded the response observed with either condition alone (**Supplemental Fig. S3A**). Analysis of proteins associated with PI3K-Akt signaling identified multiple targets with strong synergistic responses, supporting a regulatory role for this pathway during the earliest stages of multiciliated cell fate specification (**Supplemental Fig. S3B**). These phosphoproteomic findings were further validated by immunoblot analysis of phospho-AKT across all four experimental groups using four independent primary BC donor lines (**Supplemental Fig. S3C)**. Akt has three key phosphorylation sites at residues T308, S473 and T450 (24, 25). The ratios of p-AKT^T308^:total AKT and p-AKT^S473^:total AKT were reduced following Notch inhibition and were further significantly decreased when Notch inhibition was combined with MCIDAS induction. In contrast, MCIDAS induction alone did not significantly alter AKT phosphorylation. Total AKT levels and phosphorylation at AKT^T450^ remained unchanged across conditions (**Supplemental Fig. S3D**). Consistent with reduced PI3K-Akt pathway activity, the downstream effector p-P70S6K^T389^:P70S6K showed a similar pattern of regulation to p-AKT^S473^ and p-AKT^T308^ (**Supplemental Fig. S3C**).

Together, these findings identify reduced Akt phosphorylation as a feature of the Notch-inhibited, MCC-permissive state. Importantly, these observations suggest that Akt signaling is dynamically regulated during early MCC differentiation rather than uniformly activated or suppressed. Previous studies have demonstrated that disruption of PI3K-Akt signaling alters airway epithelial differentiation and impairs MCC formation (26), while additional evidence implicates this pathway in airway epithelial progenitor maintenance and regional fate specification (27). However, how Akt signaling contributes to the transition from early MCC specification to subsequent differentiation remains unclear.

### Akt activity is required for early multiciliated cell differentiation

Having established a role for Akt signaling in MCC differentiation using the submerged culture model under pharmacologic Notch inhibition, we next investigated the functional consequences of Akt inhibition in differentiating ALI cultures, which more closely model the *in vivo* airway epithelium (**Fig. 2A**). We first evaluated phosphorylation of the key Akt activation residues T308 and S473 in day 4 ALI cultures. Consistent with findings from submerged cultures exposed to Notch inhibition for a comparable duration, ALI differentiation was associated with reduced phosphorylation at both Akt activation sites and decreased activation of the downstream effector P70S6K (**Fig. 2B-C**). To determine the functional requirement for Akt activity during early multiciliogenesis, differentiating ALI cultures were treated with the Akt inhibitor MK2206 (1 μM). MK2206 selectively inhibits the pleckstrin homology (PH) domain of Akt, preventing membrane localization and subsequent phosphorylation at T308 and S473 (28). Surprisingly, and in contrast to the transcriptional changes observed in submerged cultures, pharmacologic inhibition of Akt during the first 4 days of ALI differentiation markedly impaired BC differentiation toward MCCs (**Fig. 2D**). Consistent with this phenotype, HEATR2, an early ciliogenesis factor required for axonemal assembly (29), was significantly reduced following Akt inhibition (**Fig. 2E**). Immunofluorescence analysis of day 4 ALI cultures further demonstrated a reduction in cells undergoing multiciliogenesis in response to Akt inhibition, as shown by decreased pericentrin (PCNT) - positive centrioles and reduced acetylated α-tubulin staining of early cilia axonemes (**Fig. 2F-G**). Expression of the goblet cell marker, MUC5AC, was similarly reduced by Akt inhibition, however detection of the club cell lineage was enhanced, with increased *SCGB1A1* transcript levels and elevated CC10 protein expression detected in ALI cultures (**Fig. 2H-I**). Together, these observations reveal an important distinction between the physiological reduction in Akt phosphorylation associated with early differentiation and the consequences of pharmacological Akt inhibition. Although reduced Akt phosphorylation accompanies the MCC-permissive state, sufficient Akt signaling appears necessary to support progression through the multiciliogenesis program.

### Sustained Akt inhibition impairs mucociliary maturation and promotes retention of club cell characteristics

To determine how sustained Akt inhibition influences epithelial differentiation and mucociliary maturation, we compared ALI cultures treated continuously with MK2206 for 21 days with vehicle-treated controls (**Fig. 3A-B)**. Akt inhibition promoted the early accumulation of SCGB1A1-expressing cells but subsequently impaired progression toward a mature mucociliary epithelium (**Supplemental Fig. S4A**). Rather than developing a mature pseudostratified mucociliary epithelium, Akt-inhibited cultures exhibited a thinner, predominantly cuboidal epithelial morphology (**Fig. 3C-D**). Epithelial thickness was significantly reduced after both 4 and 21 days of differentiation (**Fig. 3E**). These structural changes were accompanied by impaired mucociliary function. The proportion of actively ciliated epithelial surface was significantly reduced following Akt inhibition (**Fig. 3F**), together with decreased mucociliary transport measured by bead tracking (**Supplemental Fig. S4C)**. To determine whether this intermediate club cell state retained the capacity to resume differentiation toward mucociliary phenotypes, we withdrew the Akt inhibitor after 7 days of ALI culture and allowed the cells to continue differentiating under standard conditions (**Fig. 3G**). MCC differentiation was assessed by immunoblotting for FOXJ1 (30, 31), a key transcriptional regulator of multiciliogenesis (**Fig. 3H**). In control cultures, FOXJ1 protein was detectable by day 7, increased by day 14, and remained elevated through day 21. In contrast, FOXJ1 expression was barely detectable under continuous Akt inhibition. Withdrawal of MK2206 after seven days resulted in partial recovery of FOXJ1 protein expression by day 21 (**Fig. 3I**), consistent with representative immunofluorescence observations (**Fig. 3J)**. Together, these findings demonstrate that sustained Akt inhibition impairs mucociliary epithelial maturation and promotes persistence of club cell characteristics. Importantly, the partial recovery of FOXJ1 following inhibitor withdrawal indicates that the differentiation defect is not irreversible and that cells retain some capacity to resume the multiciliogenesis program when Akt inhibition is relieved.

**Figure 3.**
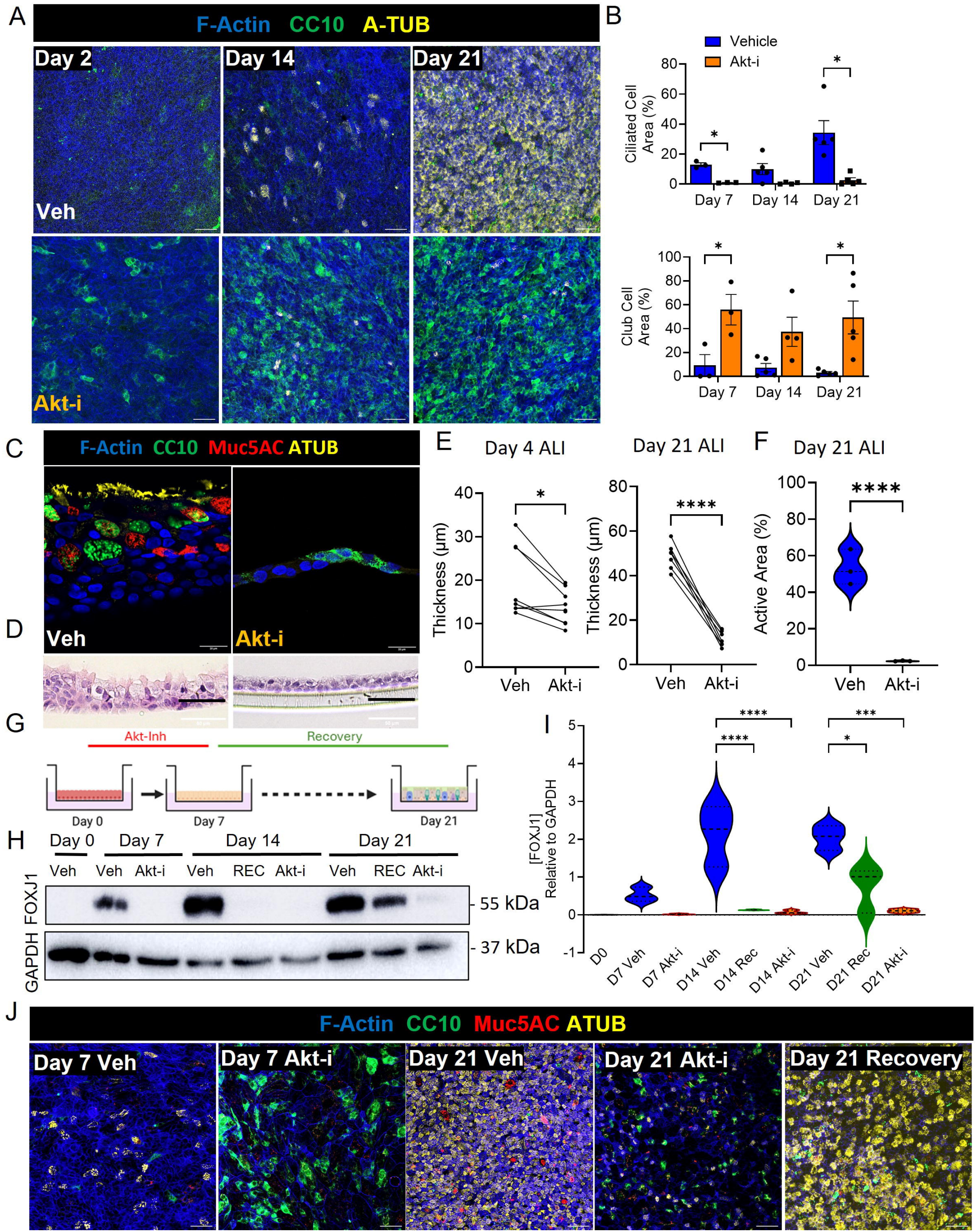
Sustained Akt inhibition impairs mucociliary maturation and promotes retention of club cell characteristics. **A**) *En face* IF staining of ciliated cell markers PCNT and ATUB, and club cell markers CC10 in BCs differentiated for 21 days in the presence and absence of Akt inhibitor (MK2206); Scale bar represents 50µm. **B**) Quantitation of percentage ciliated area and club cell population from conditions shown in (**A**). **C-D**) IF and H&E staining of BCs differentiated for 21 days in the presence and absence of MK2206 showing expression of ATUB, CC10, goblet cell marker MUC5AC and nuclei (DAPI); scale bars represent 20 µm and 50 µm, respectively. **E**) Thickness of epithelial layers differentiated at the ALI for 4 and 21 days with Akt inhibition. **F**) Difference in the actively beating ciliated area in the culture alongside a schematic timeline for Akt inhibition and rescue during ALI differentiation. **G**) Representative western blots showing expression of FOXJ1 protein in during Akt inhibition for 7 days followed by 14 days of recovery (**H**) and quantitation of blots (**I**). Data was normalized to GAPDH and compared using a one-way ANOVA and multiple comparisons test with significance at *P < 0.05, ***P < 0.001, ****P < 0.0001. **J**) IF of BCs stained with ATUB, CC10, MUC5AC and F-Actin differentiated in the presence of Akt inhibition for 7 days and 14 days of recovery as outlined in schematic (**G**). Scale bar represents 50µm.

### The requirement for Akt signaling is dependent on the timing of inhibition

The partial recovery of multiciliated differentiation following MK2206 withdrawal suggested that the requirement for Akt signaling may vary during epithelial differentiation. To investigate this possibility, we modulated Akt activity at distinct stages of ALI culture **(Fig. 4A**). Continuous Akt inhibition from the onset of differentiation markedly impaired multiciliogenesis, with a substantial proportion of cells retaining SCGB1A1 expression through day 21 **(Fig. 4B**). In contrast, delaying Akt inhibition until day 4 produced a less pronounced differentiation defect. Although multiciliogenesis remained significantly reduced relative to controls, these cultures retained the capacity to generate ciliated and secretory cell populations and exhibited greater ciliated surface coverage than cultures exposed to MK2206 from day 0 **(Fig. 4C**). We next examined whether pharmacological activation of Akt altered epithelial differentiation. Treatment with the Akt activator SC79, initiated at either day 0 or day 4, did not significantly change mucociliary differentiation relative to vehicle-treated controls (**Fig. 4D-E**). Together, these findings identify a critical temporal requirement for Akt signaling during early airway epithelial differentiation. The greater sensitivity to inhibition initiated at day 0, compared with day 4, suggests that Akt activity is particularly important during the initial stages of lineage progression. However, the absence of an effect following Akt activation indicates that increasing Akt activity alone is insufficient to enhance multiciliogenesis under standard differentiation conditions.

**Figure 4.**
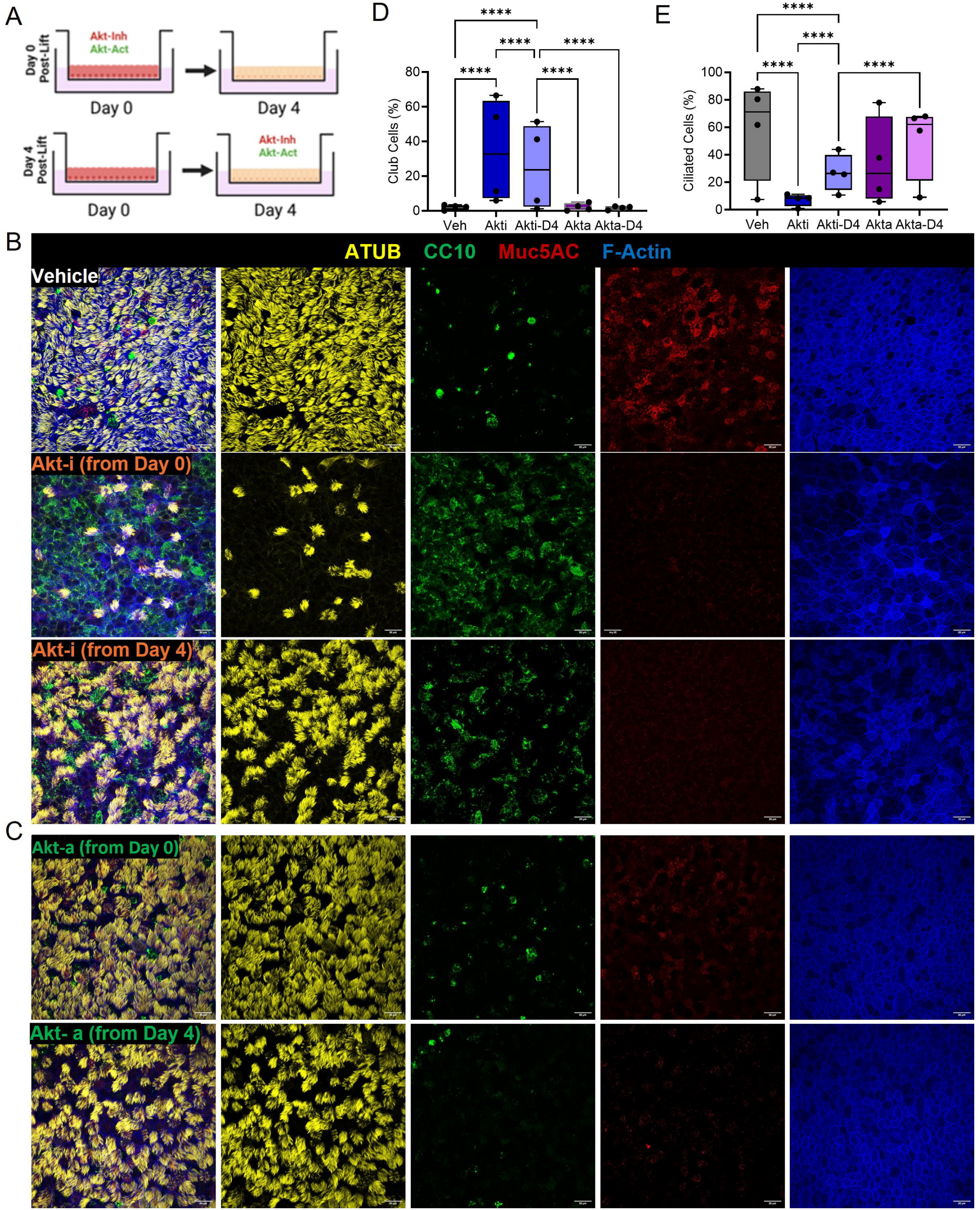
Akt signaling is required during a critical early window of airway epithelial differentiation. **A**) Schematic representing the timeline for ALI differentiation and treatments with MK2206 and SC-79 at day 0 and day 4 post lift. **B-C**) Representative *en face* IF images of fully differentiated epithelia stained with ATUB, CC10, MUC5AC and F-Actin upon treatment with MK22026 and SC-97 at day 0 and day 4 post lift; scale bar represents 20 µm (**D-E**). Quantification of ciliated cell percentage and club cell population from the *en face* stained IF images after treatment with MK2206 or SC-79 after 0 day and 4 days post lift. Data was analyzed with 2-way ANOVA for multiple comparisons with significance at ****P < 0.0001.

### Akt activation restores multiciliated differentiation following DNA-PK inhibition

To investigate mechanisms linking Notch inhibition, Akt signaling, and multiciliogenesis, we examined the potential contribution of DNA damage response (DDR) signaling to early epithelial fate transitions. Emerging evidence implicates DNA repair-associated pathways in epithelial differentiation and cell fate regulation (32, 33). Previous studies have demonstrated interactions between Notch signaling and DNA repair pathways, including DNA-dependent protein kinase (DNA-PK), a central regulator of non-homologous end joining that has also been implicated in Akt^Ser473^ phosphorylation (32, 34, 35). Together with recent reports linking DNA repair-associated processes to multiciliogenesis (17), these findings prompted us to investigate whether DNA-PK contributes to Akt-dependent airway epithelial differentiation (**Fig. 5A**). Similar to Akt inhibition, pharmacological inhibition of DNA-PK using NU7441 (1 µM) impaired multiciliogenesis and promoted the retention of club cell characteristics, resulting in an increased proportion of SCGB1A1^+^ cells and a corresponding reduction in differentiated multiciliated cells (**Fig. 5B, middle panels**). To investigate the functional relationship between DNA-PK and Akt signaling, we examined whether pharmacological Akt activation could overcome the differentiation defect induced by DNA-PK inhibition. Treatment with SC79 restored multiciliated differentiation despite continued DNA-PK inhibition, demonstrating that Akt activation was sufficient to rescue the differentiation phenotype under these conditions (**Fig. 5B, lower panels**). We next examined whether Akt activation influenced DNA-PK phosphorylation. SC79 treatment did not increase DNA-PK phosphorylation (**Fig. 5C**), suggesting that the rescue of multiciliated differentiation was not accompanied by increased DNA-PK phosphorylation. Together, these findings demonstrate that DNA-PK and Akt signaling are functionally linked in the regulation of airway epithelial differentiation. The ability of Akt activation to restore multiciliogenesis despite DNA-PK inhibition suggests that Akt signaling can compensate for impaired DNA-PK activity, although these experiments do not establish a strictly linear signaling hierarchy. Importantly, the similar accumulation of SCGB1A1^+^ cells following inhibition of either kinase suggests that both pathways contribute to progression beyond a club cell-associated differentiation state toward mature multiciliated epithelial cells.

**Figure 5.**
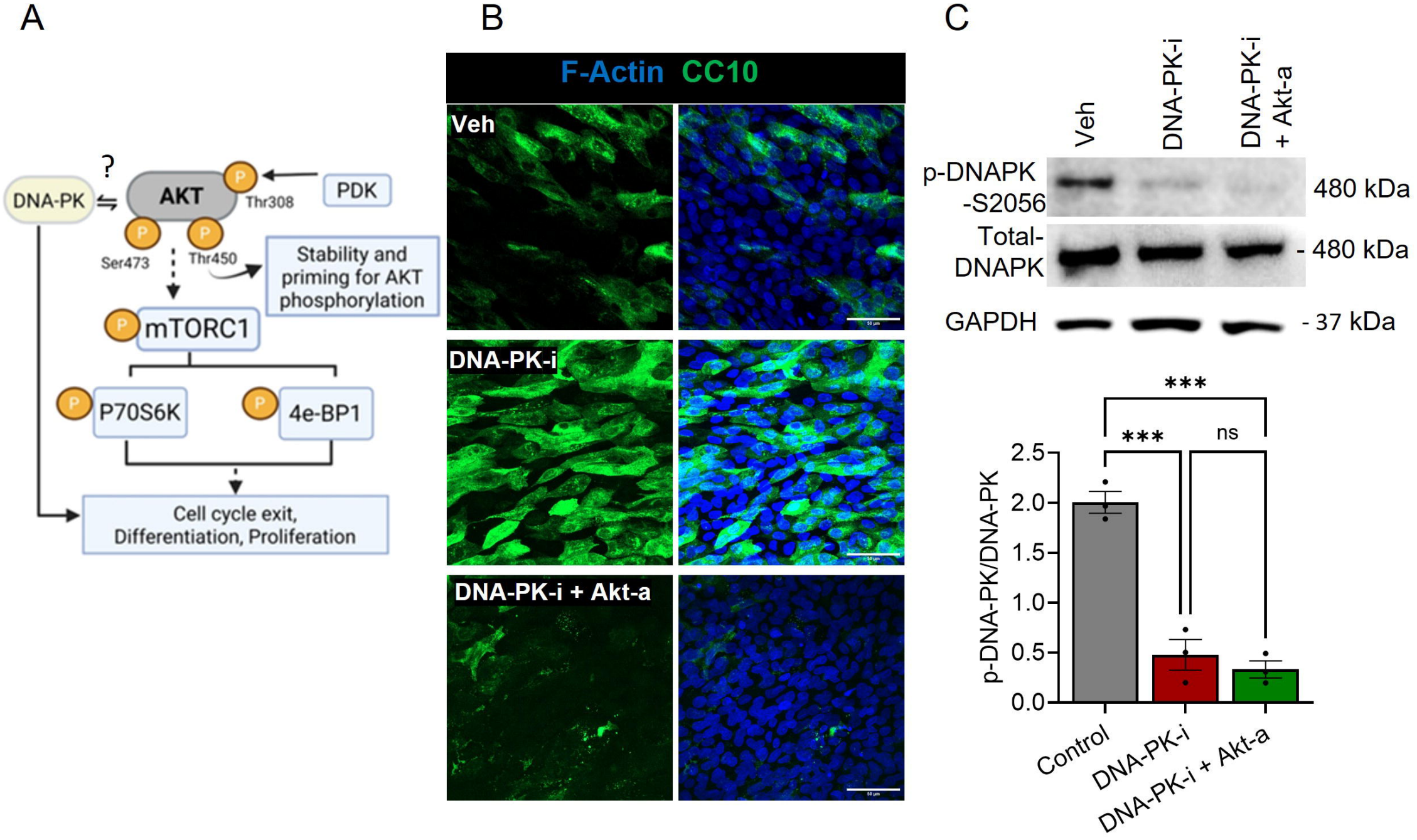
Akt activation restores multiciliated differentiation following DNA-PK inhibition. **A**) Proposed mechanism of Akt modulation involving DNA-PK inhibition promoting centriole amplification followed by Akt activation supporting multiciliated fate. **B**) Representative *en face* IF images from ALIs treated with NU7441 and NU7441+ SC-79 showing expression of ATUB, CC10, MUC5AC and F-Actin; Scale bar represents 50 µm. **C**) Representative western blot and quantification normalized to GAPDH for p-DNA-PK-S2056 and total DNA-PK upon treatment with NU7441 and NU7441+SC-79, data represents mean ± SEM, compared with a one-way ANOVA and multiple comparisons test with significance at *P < 0.05.

### Akt signaling regulates early centrosomal organization during airway epithelial differentiation

To investigate whether DDR-associated pathways are transcriptionally regulated during early airway epithelial differentiation, we examined the temporal expression of selected DDR and multiciliogenesis-associated genes following initiation of BC differentiation at the ALI. Expression of the cell cycle-associated gene *CCNO* (36, 37), which is required for centriole amplification during multiciliogenesis, and *SASS6* (38, 39), a key component of the centriole cartwheel required for procentriole formation, increased significantly at 24 hours after initiation of differentiation (**Fig. 6A**). Interestingly, expression of the DDR-associated genes *FANCA* and *FANCD2* increased significantly within the first 12 hours of differentiation, preceding the observed increase in *CCNO* and *SASS6*. These findings reveal temporally distinct changes in DDR-associated and centriole biogenesis-associated gene expression during early airway epithelial differentiation, suggesting that activation of DNA repair-associated programs may coincide with early events preceding centriole amplification. To further investigate the contribution of Akt signaling to these early differentiation events, ALI cultures were treated with the Akt inhibitor MK2206 beginning at 6, 12, or 24 hours after initiation of differentiation. Immunofluorescence analysis revealed a significant reduction in the number of discrete PCNT-positive puncta following Akt inhibition, accompanied by the appearance of enlarged PCNT-positive structures (**Fig. 6B–C**). PCNT is a major component of the pericentriolar material involved in centrosome organization and microtubule nucleation (40, 41).Thus, the reduction in discrete PCNT-positive puncta and altered morphology of PCNT-positive structures suggest that Akt inhibition disrupts centrosome-associated organization during early airway epithelial differentiation. Together, these findings identify early changes in DDR-associated gene expression that precede increased expression of centriole biogenesis-associated genes and demonstrate that Akt signaling contributes to the organization of centrosome-associated structures during early airway epithelial differentiation.

**Figure 6.**
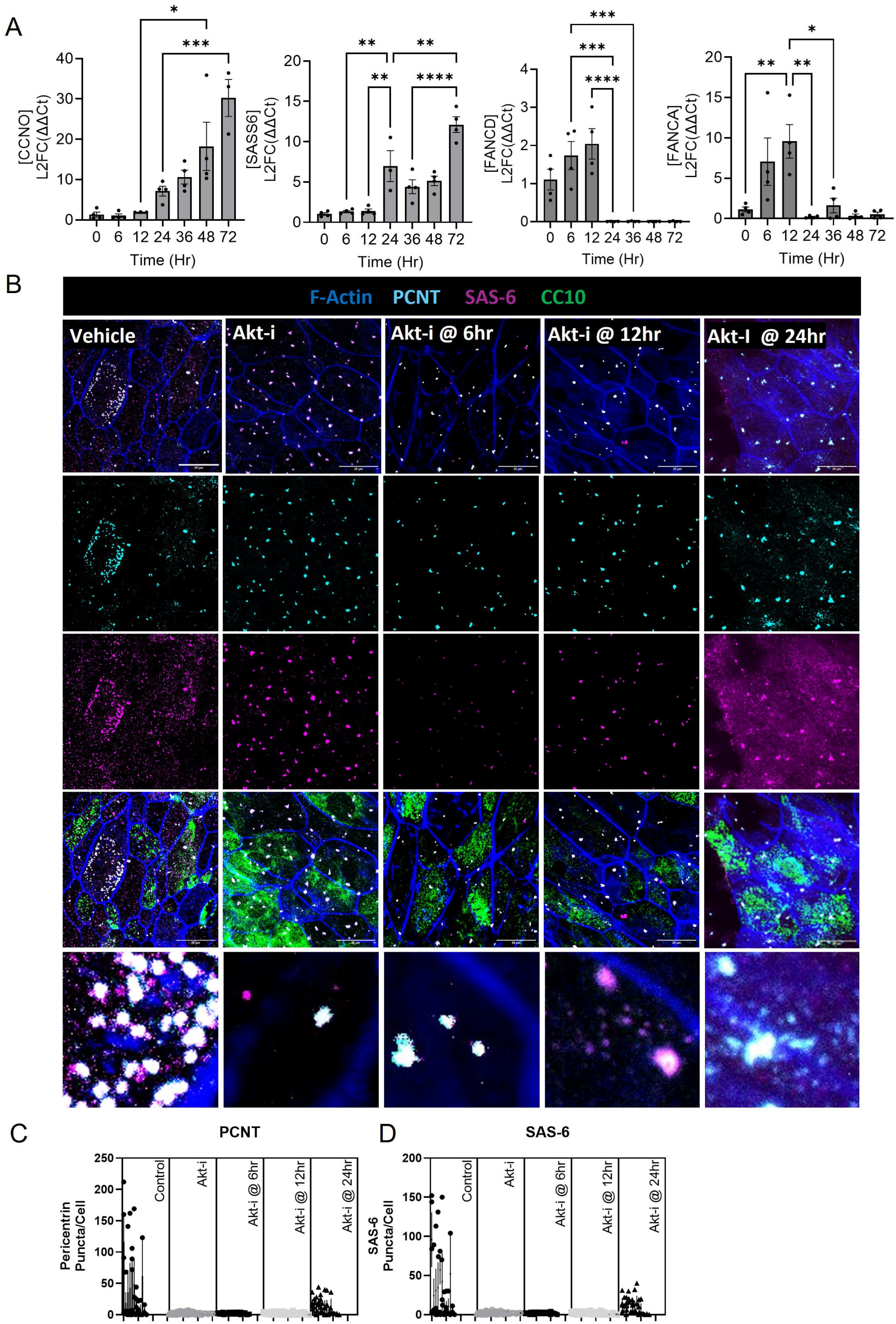
Akt inhibition disrupts centrosome-associated organization during early airway epithelial differentiation. **A**) qRT-PCR for cell cycle marker *CCNO*, centriole marker *SASS6* and DNA repair genes *FANCA* and *FANCD* expression BCs differentiated for 72 hours. Data represents mean ± SEM and is compared using a one-way ANOVA and multiple comparisons test with significance at *P < 0.05, **P < 0.01, ***P < 0.001, ****P < 0.0001. B) *En face* IF image of 7 Day differentiated ALI culture treated with Akt-i at 0, 6, 12 and 24 hr post airlift showing pericentrin (PCNT) amplification, SAS-6 puncta, CC10 and F-Actin, scale bar represents 20µm. **C-D**) Quantitation of pericentrin (PCNT) and SAS-6 per cell from the IF images shown in (**B**), Data represents mean ± SEM and is compared using a one-way ANOVA and multiple comparisons test with significance at ***p < 0.001, ****p < 0.0001.

### Akt and DNA-PK inhibition promote FOXA2 nuclear accumulation associated with retention of club cell characteristics

FOXA2 cooperates with NKX2.1 to regulate airway epithelial differentiation and maintain epithelial cell identity (42). In our ALI differentiation model, FOXA2 expression peaked between 12 and 24 hours after initiation of differentiation before declining after 36 hours (**Supplemental Fig. S5**). Previous studies have identified DNA-PK as a regulator of FOXA2 transcriptional activity through phosphorylation at Ser^283^ (43), suggesting a potential link between DNA-PK signaling and FOXA2 function during epithelial differentiation. To investigate this relationship, we examined FOXA2 localization following pharmacological inhibition of DNA-PK or Akt. Inhibition of either kinase increased nuclear accumulation of FOXA2 as early as 12 hours after initiation of differentiation (**Fig. 7A**). Similarly, exposure to UV-induced genotoxic stress promoted FOXA2 nuclear accumulation in differentiating BCs (**Fig. 7B**). Notably, these changes parallel our earlier observations that inhibition of either DNA-PK or Akt increases the proportion of SCGB1A1^+^ cells while impairing multiciliated differentiation (**Fig. 5**). Together, these findings suggest that altered Akt and DNA-PK signaling is associated with increased nuclear FOXA2 accumulation and retention of club cell characteristics, potentially contributing to impaired progression toward a multiciliated cell fate.

**Figure 7.**
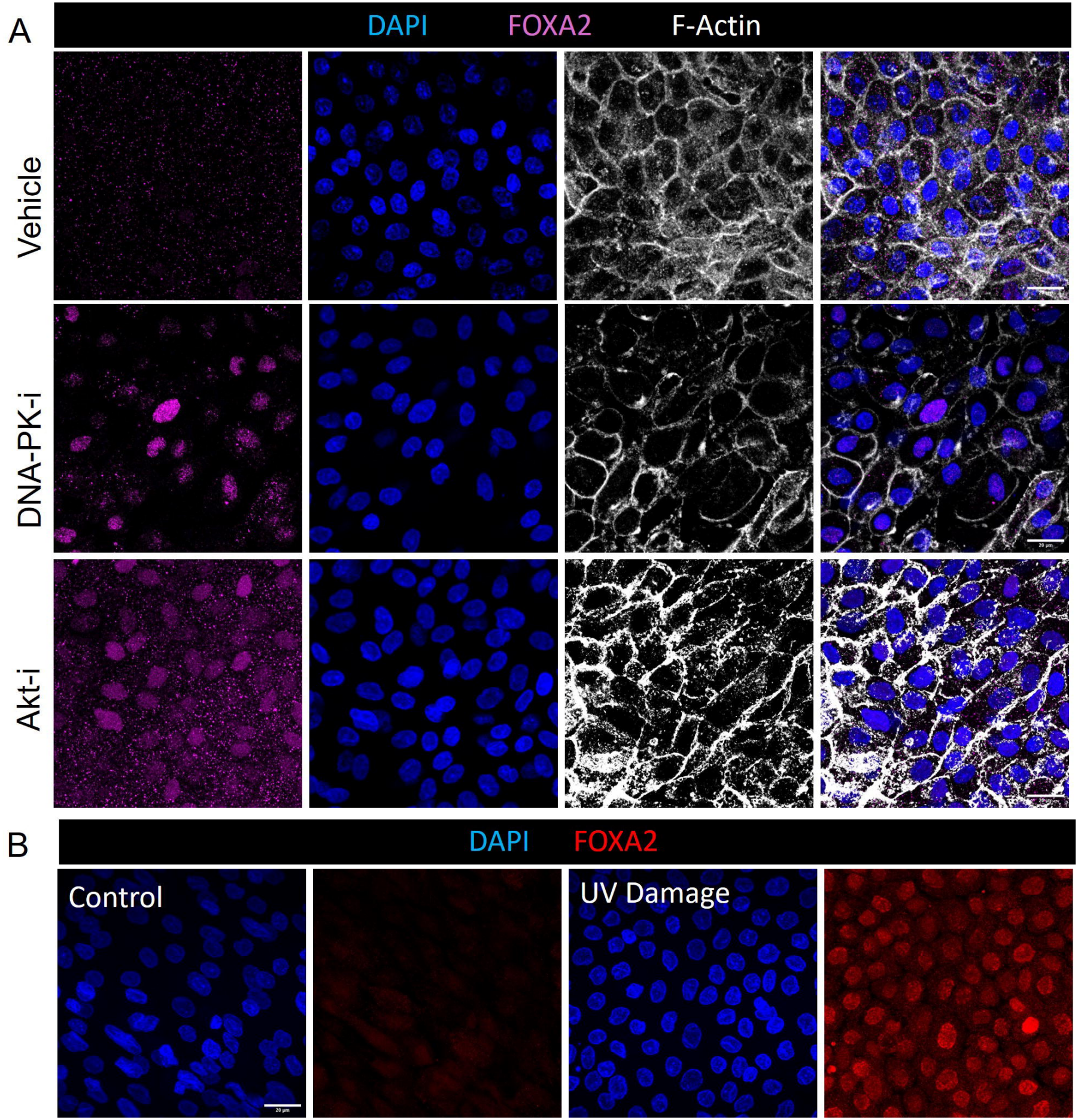
Akt and DNA-PK inhibition promote FOXA2 nuclear accumulation associated with retention of club cell characteristics. **A)** Representative *en face* IF image showing FOXA2 nuclear localization upon Akt inhibition and DNA-PK inhibition in BCs differentiated for a total of 12 hrs. Scale bar represents 20 µm. **B**) Representative *en face* IF image in BCs differentiated for a total of 12 hr with and without UV exposure. Scale bar represents 20 µm.

## DISCUSSION

The differentiation of airway BCs into functional MCCs requires coordinated regulation of cell fate specification, cell-cycle exit, centriole amplification, and ciliary maturation (15, 33, 44). Although the transcriptional machinery governing multiciliogenesis has been extensively characterized (45–47), the signaling mechanisms coordinating these events remain incompletely understood. Here, we identify a temporally dependent requirement for Akt signaling during early airway epithelial differentiation. Using complementary submerged and ALI differentiation models, we demonstrate that Notch inhibition and MCIDAS induction establish a transcriptional environment permissive for multiciliogenesis, accompanied by reduced Akt phosphorylation. However, pharmacological Akt inhibition impairs MCC formation, promotes persistence of SCGB1A1^+^ cells, and compromises mucociliary maturation. Delaying Akt inhibition or withdrawing the inhibitor partially preserves or restores multiciliated differentiation, respectively. Furthermore, Akt activation restores multiciliogenesis despite DNA-PK inhibition, identifying a functional interaction between these pathways. Together, these findings suggest that Akt signaling must be dynamically regulated to support progression from early lineage specification to functional multiciliated differentiation.

### Dynamic Akt signaling during early multiciliogenesis

The initiation of multiciliogenesis requires BCs to exit the proliferative cell cycle and activate a specialized transcriptional program supporting centriole amplification (48, 49). Reduced Notch signaling favors MCC differentiation, while MCIDAS associates with E2F4/5 and DP1 to activate genes required for centriole biogenesis and ciliogenesis (45, 50, 51). This transition requires coordination between cell-cycle regulatory machinery and extensive structural remodeling. Akt regulates cell growth, metabolism, survival, and proliferation (13, 14, 51), making it a potential mediator of this transition. We observed reduced Akt phosphorylation at Thr308 and Ser473 following Notch inhibition, with further reductions under combined Notch inhibition and MCIDAS induction. Similar changes occurred during early ALI differentiation, accompanied by reduced phosphorylation of the downstream effector p70S6K. These observations suggest that attenuation of Akt-associated signaling accompanies establishment of an MCC-permissive state. Importantly, pharmacological Akt inhibition produced the opposite outcome, markedly impairing multiciliogenesis. This distinction suggests that physiological attenuation of Akt signaling differs from more extensive pharmacological inhibition. Rather than requiring complete Akt suppression, successful multiciliogenesis may depend on maintaining sufficient Akt activity while allowing differentiation-associated changes in downstream signaling. Whether this reflects specific signaling thresholds, temporal regulation, or differential engagement of Akt effectors remains to be determined.

### Akt signaling coordinates centriole-associated processes and epithelial differentiation

Following MCC specification, differentiating cells initiate extensive centriole amplification to generate the basal bodies required for motile cilia assembly (48, 52). This process depends on the MCIDAS–E2F transcriptional program and coordinated expression of centriole-associated proteins (13, 53). Our findings suggest that Akt signaling contributes to these early events. Akt inhibition reduced the number of discrete PCNT-positive puncta, altered PCNT-positive structures, and reduced SAS-6-associated measurements. These effects were most pronounced when inhibition began early, whereas delaying inhibition until 24 hours produced a less severe phenotype. These findings implicate Akt signaling in early centriole-associated organization, although changes in PCNT-positive puncta do not directly establish altered centriole number. Similarly, reduced SAS-6 may reflect impaired centriole biogenesis or differences in differentiation progression. Nevertheless, the temporal sensitivity to Akt inhibition, together with reduced ciliogenesis-associated markers, supports an important role for Akt during the early stages of multiciliogenesis. A particularly striking finding was the accumulation of SCGB1A1^+^ cells following Akt inhibition. Sustained inhibition impaired MCC differentiation, reduced epithelial thickness and ciliated surface coverage, and compromised mucociliary transport. These observations suggest that Akt signaling contributes to progression beyond an early club cell-associated differentiation state toward a mature mucociliary epithelium. Importantly, withdrawal of MK2206 after seven days partially restored FOXJ1 expression, while delaying inhibition until day 4 produced a less severe differentiation defect. These findings suggest that Akt inhibition does not irreversibly eliminate the capacity for multiciliogenesis. However, whether individual SCGB1A1^+^ cells subsequently differentiate into MCCs remains unresolved and would require lineage tracing.

### Functional interactions between DNA-PK, Akt, and epithelial lineage progression

Emerging evidence implicates DDR-associated pathways in multiciliogenesis (16, 17). DNA-PK is a central regulator of DNA repair and has also been linked to Akt phosphorylation and cellular survival signaling (54–56). Our findings extend this relationship to airway epithelial differentiation. Similar to Akt inhibition, pharmacological DNA-PK inhibition impaired multiciliogenesis and increased the proportion of SCGB1A1^+^ cells. Importantly, Akt activation using SC79 restored multiciliated differentiation despite continued DNA-PK inhibition. These findings demonstrate a functional interaction between DNA-PK and Akt signaling and suggest that Akt activation can compensate for impaired DNA-PK activity during multiciliogenesis. However, they do not establish a strictly linear DNA-PK–Akt pathway. The relationship may involve context-dependent or parallel regulatory mechanisms. Our transcriptional analysis also identified early increases in the DDR-associated genes *FANCA* and *FANCD2*, preceding increased expression of the centriole biogenesis-associated genes *CCNO* and *SASS6*. Although these observations do not demonstrate activation of DNA repair or establish that centriole amplification generates DNA damage, they suggest that DDR-associated transcriptional programs are temporally coordinated with early differentiation events. FOXA2 provides another potential connection between Akt, DNA-PK, and epithelial lineage regulation. FOXA2 cooperates with NKX2.1 to regulate airway epithelial differentiation (42, 57), while DNA-PKcs has been implicated in regulating FOXA2 transcriptional activity through phosphorylation at Ser^283^ (43). We observed increased nuclear FOXA2 accumulation following either Akt or DNA-PK inhibition, as well as after UV-induced genotoxic stress. Notably, increased nuclear FOXA2 coincided with retention of SCGB1A1^+^ cells and impaired MCC differentiation following kinase inhibition. These observations raise the possibility that altered FOXA2 regulation contributes to persistence of club cell-associated characteristics when Akt or DNA-PK signaling is disrupted. However, nuclear accumulation does not necessarily indicate increased transcriptional activity, and the relationship between FOXA2 localization and the differentiation phenotype remains correlative. Further studies will be required to determine whether FOXA2 directly contributes to altered lineage progression or reflects a broader response to cellular stress.

## Conclusions

Collectively, our findings identify a critical temporal requirement for Akt signaling during airway epithelial differentiation. Although reduced Akt phosphorylation accompanies establishment of an MCC-permissive transcriptional state, sufficient Akt activity is required for subsequent centriole-associated processes, multiciliogenesis, and mucociliary maturation. Akt inhibition promotes persistence of SCGB1A1^+^ cells and impairs differentiation, with partial recovery following inhibitor withdrawal. Furthermore, the ability of Akt activation to restore multiciliogenesis following DNA-PK inhibition identifies a functional interaction between these signaling pathways. Together, these findings support a model in which coordinated Akt signaling contributes to progression from early epithelial fate specification toward functional multiciliated differentiation.

## MATERIAL AND METHODS

### Cell Procurement and Culture

Primary human bronchial epithelial basal stem cells (BCs) used in the study were isolated from donor lungs provided de-identified through the Cells, Tissues and Models core in the Precision Medicine Center for CF at the University of Iowa with IRB approval from the University of Iowa (IRB #) or procured in the Ryan Laboratory at University of Southern California as previously described (58). Cells from both locations were provided to the laboratory with IRB exemption and deemed “not human subjects research” by the IRBs of both the University of Iowa and the University of Southern California. Cells were cultured in Pneumacult-Ex Plus Basal Medium (StemCell Technologies #05040) and PnuemaCult-ALI (StemCell Technologies #05001) was used for differentiation of cells on Trans-well inserts (Corning #3470, #3460). PureCol (Advanced Biomatrix #5005) was used for coating the surface for expansion of cell cultures by following manufactures product guidelines. Extensive list of reagents and media used in the study is provided in **Supplemental Table S1**.

### Lentivirus Generation and Infection of HBECs

Lentiviruses used in this study were generated at the University of Iowa Viral Vector Core (http://www.medicine.uiowa.edu/vectorcore). Doxycycline inducible FLAG tagged-Multicilin **(Supplemental Fig. S1)** lentiviral transfer plasmid was received as gift from Alvarez R & Verma IM, (Unpublished, The Salk Institute). HIV-Tre-FLAG-mMCI-EF1a-rtTA-T2Apuro was cloned using 3^rd^ generation Lentiviral particles generation and virus was concentrated for use in our study. Viral titer was used to determine the MOI by serial dilutions of viral stocks to inoculate the diluted samples into replicating cell cultures across with no virus control group. To obtain a stable cell line, BCs from at least four donors **(Supplemental Table S2.)** were transduced at an MOI of 10 supplemented with 1μg/mL polybrene (Millipore, TR-1003-G) for 24 hr to overexpress MCIDAS. Media was changed after 24 hrs and at 48 hrs, the cells were selected by adding 1μg/mL Puromycin (Gibco^™^, #A1113803) to the medium for 4 days. Selection controls included BCs without lentiviral infection, these cells did not survive puromycin selection. BCs from independent wells of Control (n≥3) and doxycycline inducible MCIDAS (n≥3) were used as experimental replicates BC stocks were cryopreserved in Pneumacult-Ex plus media with 10% DMSO.

### RNA Isolation and Bulk-RNA Seq analysis

RNA sequencing was performed on RNA isolated from three experimental replicates per condition. Total RNA from BCs was isolated using Quick-RNA prep kit (Zymo Research Cat#R1054). RNA concentration was using the NanoDropOneC Microvolume UV Spectrophotometer (Thermo Scientific). RNA was sent to Iowa Institute of Human Genetics for sequencing library constructions and sequencing. RNA was checked for purity using BioAnalyser (Agilent Technologies). Sequencing library was generated using Illumina RNA-seq Library Prep Kit according to the manufacturer’s recommendations. Index codes were added to attribute sequences to each sample. Sequencing fastq output files were pre-processed, and differential expression analysis was performed using tools available on Galaxy server (https://usegalaxy.org/). Quality check and adapter trimming of the reads were performed with fastQC (http://www.bioinformatics.babraham.ac.uk/projects/fastqc) and FastP tools (59), respectively. Reads were mapped to the human reference genome assembly (GRCh38/hg38) and BAM files were generated using RNA-STAR (60). Further genomic feature was assigned with featureCounts (61) using human genomic coordinates file. Differential gene expression analysis was performed using DEseq2 tool (62). For differential expression studies, genes with log2 fold change ≥ 1.5 (compared to Control) were considered and adjusted p value ≤ 0.05 was set as threshold value for statistical significance. normalized counts for genes with significant differential expression were used to generate heatmaps using Euclidean clustering **(Supplementary Table S3)**. pHeatmap, ggplot2, dplyr, tidyverse and their dependency packages were used for generating heatmaps and volcano plots in RStudio (63). Codes and processed data files from the analysis is available in Git-Hub repository (https://github.com/gautam-lk/RyanLab_Notch_MCIDAS). Scatter plots were prepared in GraphPad Prism (v11.00). InteractiVenn (http://www.interactivenn.net/index2.html), a web-based tool was used to generate Venn diagram(s) using significant DEGs adj. p < 0.5 compared to control group, cilia gene list **(Supplementary Table S3)** obtained from previously published reports (20, 64). Gene Ontology-based biological processes, cellular and molecular functions and KEGG pathway analysis were performed using GSEA using the clusterProfiler R package (65).

### qRT-qPCR

For each technical replicate, 500 ng of RNA was converted in complimentary DNA (cDNA) using High-Capacity cDNA Reverse Transcription Kit (Applied Biosystems, #4374967). Gene expression was then assayed by quantitative PCR using *Power* SYBR™ Green PCR Master Mix (Applied Biosystems, # 4367659) and appropriate primer pairs **(Supplemental Table S4)** in triplicate on the QuantStudio5 (Applied Biosystems, # A28575). Gene expression in BCs were normalized using human reference genes HRPT and RPLP0, respectively and log2 fold change was calculated against the average of experimental control samples.

### Phospho-Kinase Array

Protein was isolated from three biological replicates and quantified using with BCA Protein Estimation Kit (Thermo Scientific™, 23235) on a microplate reader (Tecan Austria GmbH, Austria). Three independent samples were combined and sent to Full Moon Biosciences for evaluation on their Phospho Explorer Antibody Array (Full Moon BioSystems; Cat #: PEX100). In brief, arrays were used activated, and signal was extracted. Data normalization was done to get median signal intensity of all signals on the array slide. Fold changes among samples were calculated **(Supplemental Table S5)**, For the representation purpose, “Synergy Scores” was derived from the log fold change data. It was calculated from the log fold change as compared to score was calculated using following equation: *Synergy Score = {Log2FC(MCIDAS) + Log2FC(NOTCH − i)} − Log2FC(MCIDAS + NOCTH − i)*. Scores above 1 indicate synergistic activation/increases and below −1 synergistic inactivation/decreases.

### Western Blot

Protein was collected from cells lysed with RIPA buffer (R0278) including both phosphatase (PhosSTOP™, Sigma 4906845001) and protease inhibitor cocktails (cOmplete, Millipore Sigma #11836153001) and quantified with BCA Protein Estimation Kit (Thermo Scientific™, 23235) on a Microplate reader (Tecan Austria GmbH, Austria). Protein was denatured in loading buffer by heating at 95°C for 10 min. Denatured proteins were separated on 4-12% SDS-PAGE gels and Precision Plus Protein Standards (Bio-Rad, 1610374) was used as the ladder. Proteins were transferred to polyvinylidene fluoride (PVDF) blotting membranes (Millipore) and blocked with 5% non-fat dry milk in TBST buffer (Tris-buffered saline 1X (TBS) and 0.1% Tween-20). All primary and secondary antibodies are listed in **Supplemental Table S6**. Primary antibodies for western blots were detected using horseradish peroxidase (HRP)-conjugated secondary antibodies. HRP was activated with ECL prime Peroxide Solution (Cytiva, RPN2232) and chemiluminescence images on an Amersham™ Imager 600 (GE Healthcare Life Sciences). The intensity of the bands in the blot images was quantified using Fiji software (2). The quantitative analysis of the blot intensities of blots from a minimum of three samples.

### Immunofluorescence Imaging and Analysis

BCs used for immunofluorescence were differentiated on Trans-well inserts (Corning#3470) coated with PureCol (Advanced BioMatrix #5005-100ML) and fixed in 4% paraformaldehyde in PBS at 4 °C overnight. Cells were permeabilized using 0.5% Triton X-100 in PBS for 5 min on the Benchtop rocking platform (USA Scientific #2527-2000) at room temperature. Cultures were blocked with Blocking buffer (5% bovine serum albumin, 5% normal donkey serum and 0.3%, Triton X-100, PBS) for 2 hr followed by incubation with primary antibodies (**Supplemental Table S6**) at room temperature for 2 hrs. After incubation it was washed [3x] for 5-minute with PBS and incubated in secondary antibodies for 1 hr. Upon incubation, sample was washed [3x] with PBS and counterstains (DAPI 1 µg/mL, Phalloidin 5 units/mL) diluted in PBS and incubated for 1 hr. Samples on the ALI membrane were mounted with No. 1.5 coverslips using ProLong™ Diamond Antifade Mountant (Molecular Probes™, # P36961). Fluorescent imaging was performed on Zeiss LSM880 and 980 Series Confocal microscopes or Revolution (Echo) fluorescent microscope systems. Differentiated ALI cultures were fixated in 10% neutral buffered formalin and sent to University of Iowa Pathology Core for embedding and sectioning. Top-down stained ALI samples were imaged using Z-stack feature and maximum intensity projection was used to get a compact view the pseudostratified epithelial monolayer. and Images were processed using Fiji software (2). Cilia area coverage was calculated by thresholding for positive acetylated α-tubulin staining and then dividing by the area covered by counterstain (Phalloidin), with a threshold set high enough to give the positive signal for the entire cell coverage area. For cell segmentation analysis, three independent experiments were performed.

ColorSplit, a Fiji plugin, developed by Cale A. Wineinger (Purdue University), was used for separating each color channel from the raw immunofluorescence images (.czi files) to use as inputs for CellProfiler (66) or CellPose based cell segmentation analysis (67). Cell boundaries were marked based on the F-actin staining and used to overlay with other channels to get the proportion of secretory, club and ciliated cell types using customizable CellProfiler pipeline or editable python script for CellPose. Puncta quantitation per cell was performed using custom python script (composed of CellPose and scikit-image features).

### Scanning Electron Microscopy (SEM)

ALI cultures were washed twice with PBS and fixed overnight in 2.5% glutaraldehyde prepared in 0.1 M sodium cacodylate buffer. Samples were then rinsed (3X) in 0.1 M sodium cacodylate buffer for 10 min each, followed by incubation in 1% osmium tetroxide for 1 hr. Samples were then rinsed (3X) in 0.1 M sodium cacodylate buffer for 10 min each and briefly washed with distilled deionized water. Sample dehydration was performed using a graded ethanol series consisting of 25%, 50%, and 75% ethanol for 15 min each, followed by one wash with 95% ethanol and twice with 100% ethanol for 20 min each. Samples were subsequently treated twice with hexamethyldisilane for 10 min and were air-dried overnight at room temperature in an incubator. Dried membrane was carefully excised out of the plastic insert using a fresh, sharp scalpel blade. It was then mounted apical side up onto SEM stubs and silver paint was applied around the edges for enhanced conductivity. Samples were sputter-coated using a K550 Emitech sputter coater and imaged with a Hitachi S-4800 scanning electron microscope at University of Iowa Central Microscopy Research facility.

### Cilia Beat Frequency (CBF) and Mucociliary Clearance (MCC)

The ALI cultures were washed PBS balanced salt solution (Gibco™ #14040117) before recording the video for CBF and MCC analysis. Video was recorded at 40X with a region of interest (ROI) of 1024×1024 pixels, for 500 frames frame interval of 0.022sec on a Leica (DMi8) Microscope installed. For each ALI samples, ≥ field of view (FOVs) were recorded. CBF values were measured by using the FreQ plugin (68) in the ImageJ software (69) by and results are expressed as mean CBF (Hz). For MCC analysis, FluoSpheres™ Polystyrene Microspheres (Invitrogen™ #F13083) was diluted 1:500 in PBS and added to the apical side of differentiated ALI inserts. Videos were recorded at ≥5 random FOVs with ROI of 1024×1024 pixels, for 500 frames with a frame interval of 0.022 sec. The video recordings were analyzed using Trackmate plugin in ImageJ software (70) and TrackMateR, an R package was used to calculate and plot the results.

## ACKNOWLEDGEMENTS

This project was funded by NIH NHLBI R01 grants, HL139828 (ALR) and HL153622 (ALR), Cystic Fibrosis Foundation grants RYAN21XX0 (ALR) and GAUTAM25F0 (LKG) and supported by the University of Iowa Institute of Human Genetics Genomics Division Core Facility (RRID:SCR_023422), which is supported, in part, by the University of Iowa Carver College of Medicine. Cells, Tissues and Models Core and Viral Vector Core of the Precision Medicine Center for CF, NIDDK P30 DK054759 (ALR). The authors would like to acknowledge use of the University of Iowa Central Microscopy Research Facility, a core resource supported by the University of Iowa Vice President for Research, and the Carver College of Medicine.

## AUTHOR CONTRIBUTIONS

Conceptualization, A.L.R., L.K.G. and E.J.Q.; Methodology, A.L.R., L.K.G. and E.J.Q.; Investigation and Analysis, L.K.G., E.J.Q. B.E.F., B.J.W, J.E.B.; Writing - original draft, A.L.R. and L.K.G.; Writing - review & editing, A.L.R., L.K.G and E.J.Q; Funding acquisition, A.L.R. and L.K.G.; Resources, A.L.R.; Supervision, A.L.R.

## DECLARATION OF GENERATIVE AI AND AI-ASSISTED TECHNOLOGIES

During the preparation of this work, the authors used Microsoft Copilot 365 to check spelling and grammar. After using this tool or service, the authors reviewed and edited the content as needed and take full responsibility for the content of the publication.

## RESOURCE AVAILABILITY

The data that support the findings of this study are openly available in FigShare database and DOIs are provided in the SUPPLEMENTAL INFORMATION document Further information and requests for resources and reagents should be directed to and will be fulfilled by the lead contact, Amy Ryan.

## DATA AND CODE AVAILABILITY

The RNA sequencing data generated in this study has been deposited in the NCBI Gene Expression Omnibus (GEO) (https://www.ncbi.nlm.nih.gov/geo/) under accession code GSE361704. The customized R and Python codes used for RNAseq data analysis and CellPose cell segmentation analysis can be found at GitHub repository (https://github.com/gautam-lk/RyanLab_Notch_MCIDAS).

## SUPPLEMENTAL INFORMATION

Document S1 is the main Supplemental Information and contains Figures S1–S5 and Table S1-6.

