## Supplemental Information for "DNA-PK–Akt Signaling Governs Epithelial Cell Fate During Multiciliogenesis"

**TITLE**

Amy L. Ryan, PhD

Associate Professor: Anatomy and Cell Biology

1-400, Bowen Science Building

51 Newton Road, University of Iowa

Iowa City, Iowa, 52242

E-mail: amy-l-ryan@uiowa.edu

Twitter: @RyanLabUIowa

**Supplementary Information**

The raw data supporting the data provided in the manuscript can be accessed on **FigShare** database using following digital object identifiers (DOI).

| **Raw data files associated with:** | |
| --- | --- |
| **Figure No.** | **FigShare DOI** |
| Figure 1 | 10.6084/m9.figshare.35454316 |
| Figure 2 | 10.6084/m9.figshare.35454355 |
| Figure 3 | 10.6084/m9.figshare.35454391 |
| Figure 4 | 10.6084/m9.figshare.35454424 |
| Figure 5 | 10.6084/m9.figshare.35454448 |
| Figure 6 | 10.6084/m9.figshare.35454463 |
| Figure 7 | 10.6084/m9.figshare.35454499 |

| **Raw data files associated with:** | |
| --- | --- |
| **Figure No.** | **FigShare DOI** |
| Supplemental Figure 1 | 10.6084/m9.figshare.35443141 |
| Supplemental Figure 2 | 10.6084/m9.figshare.35443147 |
| Supplemental Figure 3 | 10.6084/m9.figshare.35443156 |
| Supplemental Figure 4 | 10.6084/m9.figshare.35443165 |
| Supplemental Figure 5 | 10.6084/m9.figshare.35443171 |

| **Raw data files associated with:** | |
| --- | --- |
| **Figure No.** | **FigShare DOI** |
| Supplemental Table 1 | 10.6084/m9.figshare.35443114 |
| Supplemental Table 2 | 10.6084/m9.figshare.35443126 |
| Supplemental Table 3 | 10.6084/m9.figshare.35443096 |
| Supplemental Table 4 | 10.6084/m9.figshare.35443135 |
| Supplemental Table 5 | 10.6084/m9.figshare.35442136 |
| Supplemental Table 6 | 10.6084/m9.figshare.35443174 |

**SUPPLEMENTAL TABLES**

**Supplemental Table S1: List of reagents and media used in this study**

| **Reagents/Kits** | **Manufacturer** | **Catalog No.** |
| --- | --- | --- |
| NuPAGE 4-12% Bis Tris Gel | Invitrogen | NP0335BOX |
| NuPAGE™ MOPS SDS Running Buffer | Invitrogen | NP0001 |
| Bolt 4-12 % Bis Tris Plus | Invitrogen | NW04120BOX |
| 20X Bolt™ MOPS SDS Running Buffer | Invitrogen | B0001 |
| SDS sample buffer 4X | Invitrogen | NP0007 |
| Reducing Agent | Invitrogen | NP0009 |
| Antioxidants Buffer | Invitrogen | NP0005 |
| Precision Plus Protein Dual Color Standards | Bio-Rad | 1610374 |
| Transfer Buffer 20X | Invitrogen | NP00061 |
| Tris Buffer Saline 10X | Bio-Rad | 1706435 |
| ECL prime Peroxide Solution | Cytiva, | RPN2232 |
| ProLong™ Diamond Antifade Mountant with DAPI | Invitrogen | P36971 |
| ProLong™ Diamond Antifade Mountant | Invitrogen | P36961 |
| DPBS, no calcium, no magnesium 1X | Gibco™ | 14190250 |
| UltraPure™ DNase/RNase-Free Distilled Water | Invitrogen | 10977023 |
| Paraformaldehyde Solution, 4% in PBS | Thermo Scientific™ | J19943.K2 |
| TRIzol^TM^ Reagent | Invitrogen | 15596026 |
| Dextran, Texas Red, 10000 MW | Invitrogen | D1863 |
| Triton X-100 | Sigma | X100 |
| PureCol® | Advanced Biomatrix | 5005-100ML |
| Reverse transcription Kit | Applied Biosystems | 4374967 |
| SYBR Green | Applied Biosystems | 4367659 |
| BSA solution |  |  |
| Phospho Explorer Antibody Array | Full Moon BioSystems | PEX100 |
| Pierce™ BCA Protein Assay Kits | Thermo Scientific™ | 23235 |
| PrestoBlue | Thermo Scientific™ | A13261 |
| RNA™ MiniPrep Kit | Zymo Research Corporation | 50-444-597 |
| RIPA buffer | Sigma | R0278 |
| Protease inhibitor cocktails (cOmplete) | Millipore Sigma | 11836153001 |
| Phosphatase Inhibitor (PhosSTOP™) | Sigma | 4906845001 |
| MK-2206; AKT inhibitor | Cayman Chemical | 11593; CAS: 1032350-13-2 |
| SC79; AKT activator | Selleck Chemicals | S7863; CAS 305834-79-1 |
| Puromycin Di-hydrochloride | Gibco^TM^ | A1113803 |
| Polybrene | Millipore | TR-1003-G |
| Hydrocortisone | Sigma | H0396-100MG |
| Penicillin Streptomycin Solution (100X) | Thermo Scientific™ | 10378016 |
| Accutase | Innovative Cell Technologies | AT 104-500 |
| Purocol | Advanced Matrix | 5005 |
| Heparin | Sigma | H3149-100KU |
| PneumaCult™-Ex Plus Medium | StemCell technologies | 05040 |
| PneumaCult™-Ex Plus Basal Medium |  | 5041 |
| PneumaCult™-Ex Plus 50X Supplement |  | 5042 |
| PneumaCult™-ALI Medium | StemCell technologies | 05001 |
| PneumaCult™-ALI Basal Medium | StemCell technologies | 5002 |
| PneumaCult™-ALI 10X Supplement | StemCell technologies | 5003 |
| PneumaCult™-ALI Maintenance Supplement | StemCell technologies | 5004 |

**Supplemental Table S2: Human bronchial epithelial basal stem cell donors**

| **Donor No** | **Gender** | Lab ID | **Age** | **Tissue Location** | **BMI** | **Smoking status** |
| --- | --- | --- | --- | --- | --- | --- |
| 1 | M | 2023-069-H | 68 | Bronchi | 23.7 | Non-smoker |
| 2 | F | 2023-080-H | 19 | Bronchi | 30.7 | Non-Smoker |
| 3 | F | 2023-082-H | 59 | Bronchi | 26.3 | Non-smoker |
| 4 | M | 2023-83-H | 63 | Bronchi | 31.5 | Non-smoker |
| 5 | M | 2023-085-H | 63 | Bronchi | 22.6 | Non-smoker |
| 6 | F | 2024-096-H | 68 | Trachea/Distal Airway | 26.7 | Non-smoker |
| 7 | M | 2024-097-H | 44 | Bronchi | 42.8 | Non-smoker |
| 8 | M | 2024-103-H | 62 | Bronchi | 20.5 | Non- smoker |
| 9 | M | 2024-106-H | 64 | Bronchi | 22.9 | Non-smoker |

**Supplemental Table S3: Metadata for RNAseq analysis of Control/Vehicle, Multicilin (MCI), Notch-i and Multicilin (MCI)+ Notch-i.** Provided as an excel file

FigShare DOI: 10.6084/m9.figshare.35443096

**Supplemental Table S4: Oligonucleotide sequences for RT-qPCR primers.**

| **Primers** | | **Sequence** |
| --- | --- | --- |
| hSASS6 | Forward | 5’-GCCTGCACATTCCAGCAGCA-3’ |
| hSASS6 | Reverse | 5’-GTTCCTGAACCAGGGTGGCT-3’ |
| hTP73 | Forward | 5’-GCAAGCGTGCCTTCAAGCAG-3’ |
| hTP73 | Reverse | 5’-CGTGTCCTCGTCTCCATGCC-3’ |
| hFOXJ1 | Forward | 5’-GCTACTTCCGCCACGCAGAT-3’ |
| hFOXJ1 | Reverse | 5’-TTCGTCCTTCTCCCGAGGCA-3’ |
| hRPLP0 | Forward | 5’-CCGTGATGCCCAGGGAAGAC-3’ |
| hRPLP0 | Reverse | 5’-GCATCTGCTTGGAGCCCACA-3’ |
| hHPRT1 | Forward | 5’- CATTATGCTGAGGATTTGGAAAGG-3’ |
| hHPRT1 | Reverse | 5’- CTTGAGCACACAGAGGGCTACA-3’ |
| hMUC5AC | Forward | 5’-ACCAATGCTCTGTATCCTTCCC-3’ |
| hMUC5AC | Reverse | 5’-TGGTGGACGGACAGTCACT-3’ |
| hMCIDAS | Forward | 5’-TGGCGGACCAGAACCAGAGA-3’ |
| hMCIDAS | Reverse | 5’-GTTCGGCTGGCGAGTTCCTT-3’ |
| hCC10 | Forward | 5’-ACCATGAAACTCGCTGTC-3’ |
| hCC10 | Reverse | 5’-TCATAACTGGAGGGTGTGTCC-3’ |
| hFANCD2 | Forward | 5’-AGG AGA CAC CCT TCC TAT C -3’ |
| hFANCD2 | Reverse | 5’-ACC CAT ACT GGC TTC CT -3’ |
| hFANCA | Forward | 5’-CCT GAA AGG GCA CAG AAA T -3’ |
| hFANCA | Reverse | 5’- CTG CAA AGC AGA GCC TAT AA -3’ |
| FOXA2 | Forward | 5’-CGTGTTCATGCCGTTCATCC-3’ |
| FOXA2 | Reverse | 5’-GGAGCAGCTACTATGCAGAGC-3’ |
| hMYB | Forward | 5’-GAA GAC CCC GGC ACA GCA TA-3’ |
| hMYB | Reverse | 5’-TCC CCA AGT GAC GCT TTC CA-3’ |
| hCCNO | Forward | 5’-GGC GGA ATC CCG CTG TAA G-3’ |
| hCCNO | Reverse | 5’-GTC CAG AGT GTT CAC CGT CA-3’ |
| hGEMC1 | Forward | 5’-AGG AGA CC GCA GCC CAG AA-3’ |
| hGEMC1 | Reverse | 5’-GCA GCG CTT TCT TCC ACT GC-3’ |

**Supplemental Table S5: Phospho Explorer Antibody Array data.** Provided as excel sheet.

Figshare DOI: 10.6084/m9.figshare.35442136

**Supplemental Table S6: Antibody Information**

| **Antibodies** | **Source** | **Catalog No.** | **Dilution (WB)** | **Dilution (IF)** |
| --- | --- | --- | --- | --- |
| Rabbit Polyclonal anti-Phospho-Akt (Thr450) | Cell Signaling Technology | 9267 | 1000 |  |
| Rabbit Monoclonal anti-Phospho-Akt (Ser473) (D9E) XP® | Cell Signaling Technology | 4060 | 2000 |  |
| Rabbit monoclonal anti-Phospho-Akt (Thr308) (D25E6) XP® | Cell Signaling Technology | 13038 | 1000 |  |
| Mouse monoclonal anti-Akt (pan) (40D4) |  | 2920 | 2000 |  |
| Rabbit Polyclonal anti-CC10/Uteroglobin | Proteintech | 26909-1-AP | 1000 |  |
| Rabbit Polyclonal anti-GAPDH | GeneTex | GTX100118 | 3000 |  |
| Rabbit Polyclonal anti-4E-BP1 | Cell Signaling Technology | 9452 | 1000 |  |
| Rabbit monoclonal anti-Phospho-4E-BP1 (Thr37/46) | Cell Signaling Technology | 2855 | 1000 |  |
| Rabbit monoclonal anti-Phospho-p70 S6 Kinase (Thr389) | Cell Signaling Technology | 9234 | 1000 |  |
| Rabbit monoclonal anti-p70 S6 Kinase | Cell Signaling Technology | 34475 | 1000 |  |
| Rabbit Polyclonal anti-HEATR-2 | Sigma | HPA020243 | 1000 |  |
| Mouse Monoclonal anti-FOXJ1 | Invitrogen | 14-9965-82 | 1000 |  |
| Mouse Monoclonal - anti-FLAG | Sigma | F3165 | 2000 |  |
| Goat anti-Rabbit IgG H&L (HRP) | Abcam | ab6721 | 3000 |  |
| Horse anti-mouse IgG, HRP | Cell Signaling Technology | 7076 | 3000 |  |
| Phalloidin405 | Invitrogen | A30104 |  | 400 |
| Mouse Anti-SAS-6 | SantaCruz | SC-81431 |  | 200 |
| Rabbit anti-Pericentrin | Abcam | ab4448 |  | 200 |
| Rat Polyclonal anti-CC10/Uteroglobin | R & D systems | MAB4218 |  | 250 |
| Mouse anti-Acetylated α-tubulin | Abcam | ab24610 |  | 500 |
| Rabbit anti-MUC5AC | Abcam | AB198294 |  | 250 |
| DAPI | Thermo Scientific™ | 62248 |  | 1000 |
| Rabbit Anti-FOXA2 | Cell Signaling | 8186S |  | 400 |

**SUPPLEMENTAL FIGURES**

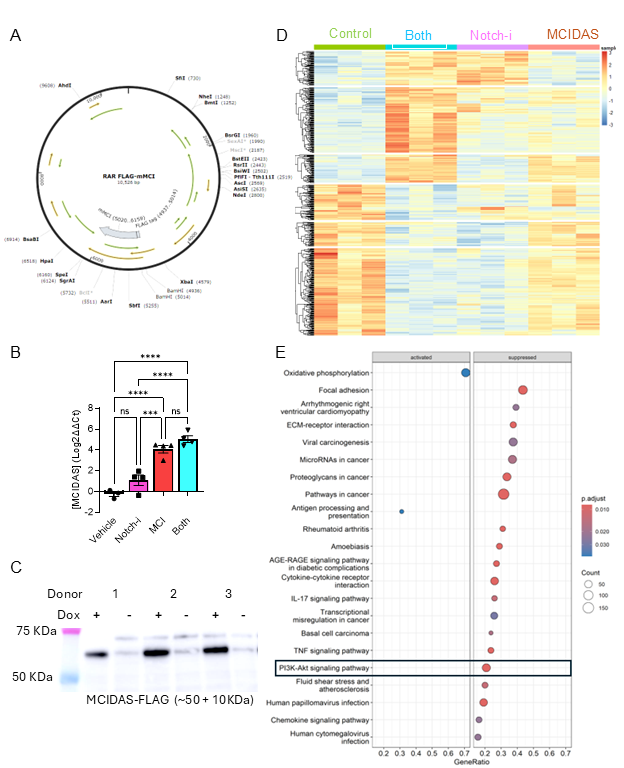
**Supplemental Figure S1: Multicilin Induction in Submerged Culture Model System. A)** Vector map of the lentiviral inducible pRAR-Flag-MCI construct. **B)** qRT-PCR showing *MCIDAS* expression for vehicle, Notch inhibited, MCIDAS induced and Both. Data represents 4 biological replicates and represents the mean ± SEM, significance is determined by a one-way ANOVA with post-hoc Tukey test, ***p < 0.001, ****p < 0.0001, ns- non-significant. **C)** Representative western blot confirming FLAG-Multicilin upon induction with doxycycline. **D)** Heatmap of total gene expression comparing Multicilin-induction (red), Notch Inhibition (pink) and both Notch-inhibition and Multicilin-induction (blue) to vehicle controls (green). **E)** KEGG pathway enrichment of significant DEGs from Notch inhibited (Notch-i), MCIDAS induced (MCI) and both conditions (Both).

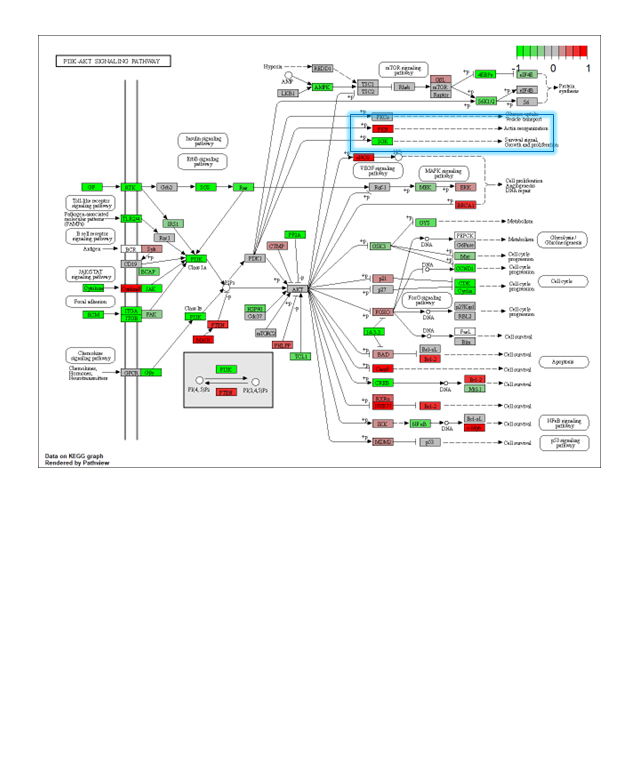

**Supplemental Figure S2: PI3K-AKT Signaling Pathway in MCC Permissive Condition.** Pathview rendered KEGG PI3K-AKT signaling pathway for the MCC permissive condition (MCIDAS-induction and Notch-inhibition) showing downstream regulation. Green - Negative/low regulation, Red - Positive/high regulation.

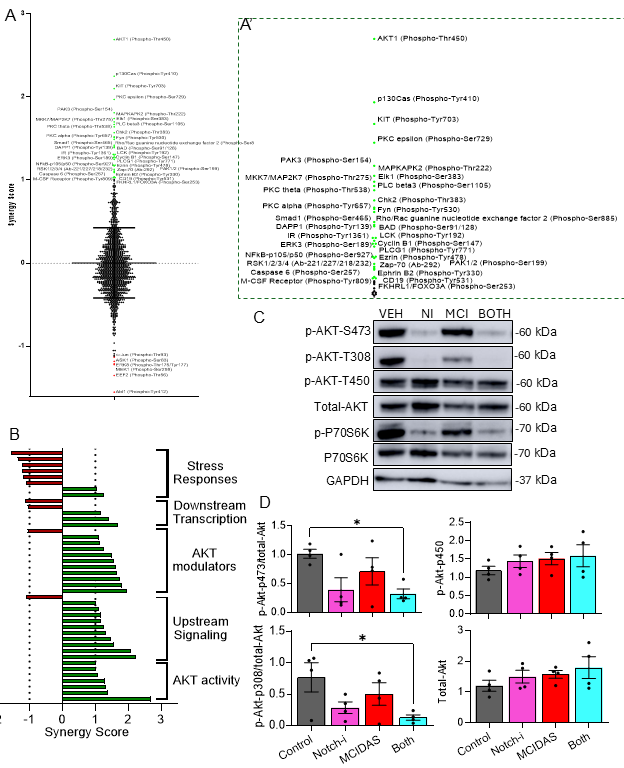
**Supplemental Figure S3: Notch Inhibition During Multiciliogenesis Influence Downstream Akt Activity. A**) Synergy plot from the Phosphokinase Explorer Array performed on protein sample isolated from BCs with MCIDAS induction + NOTCH inhibition (both) against MCIDAS induction (MCI) and Notch inhibition (Notch-i) taken together. Synergy Score = Log2FC(MCIDAS)+Log2FC(DAPT)-Log2FC(MCIDAS+DAPT), (A’ – zoom of the protein names synergistically higher). **B**) Key phosphoproteins with greater synergy scores from Phosphokinase array data mapped to PI3K- Akt Signaling pathway. Positive synergy (green bar) vs. negative synergy (red bar) **C-D**) Representative immunoblot images from BCs upon MCIDAS induction (MCI), Notch (Notch-i) and both. Three conditions are compared to vehicle control showing the expression of p-Akt-T308, p-Akt-S473, p-Akt-T450 and pan-Akt, p-P70S6K-T389, P70S6K and GAPDH, and quantitation of blots is shown in panel **D**. Data is expressed as mean ± SEM from ≥ 3 biological replicates and analyzed by one- way ANOVA with significance at *P < 0.05.

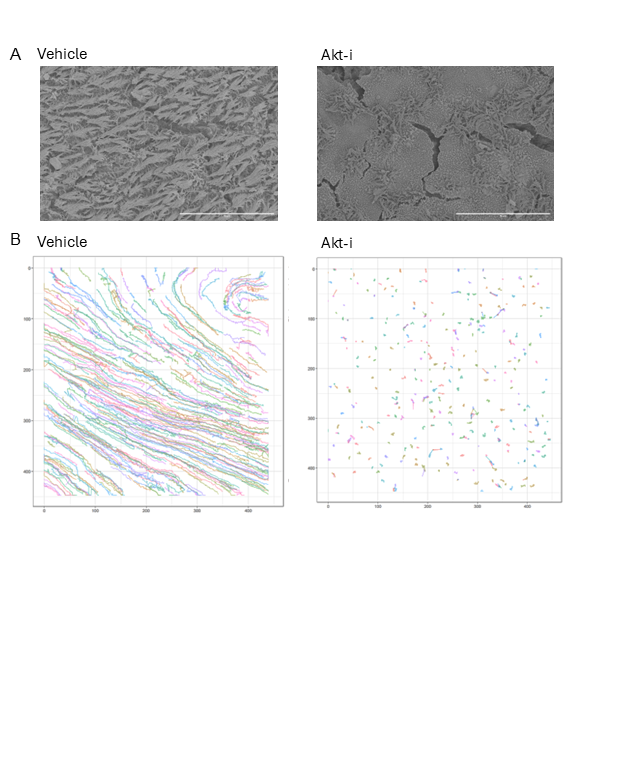

**Supplementary Figure S4: Akt Inhibition Impacting Epithelial Ultrastructure and Mucociliary Functions. A**) Representative S.E.M. images of 28 day differentiated epithelium from the top view of air liquid interface (ALI) culture in the presence and absence of Akt inhibitor. Scale bar – 50um **B**) Representative images tracking ciliary movement directionality based on fluorescent bead flow comparing vehicle and MK-2206 treated cultures. Image is representative of 6 FOV per ALI cultures from ≥3 biological donor samples.

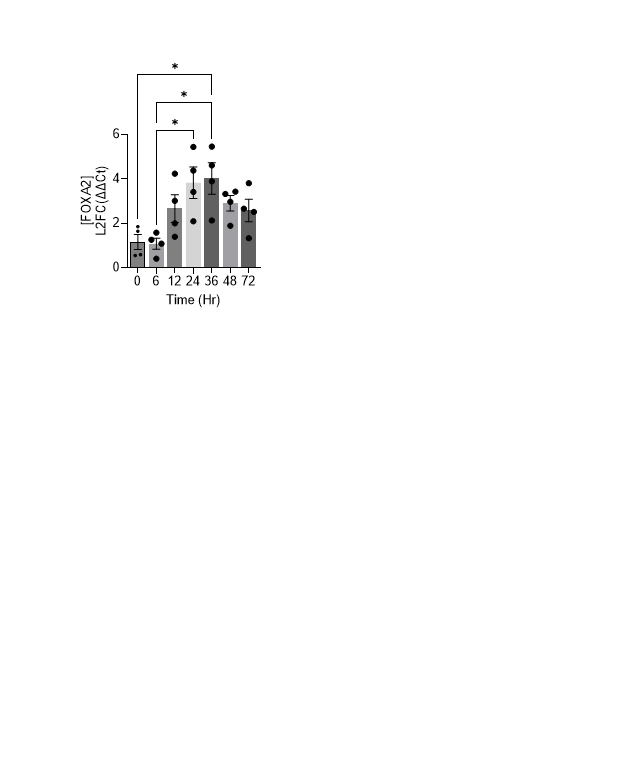
**Supplementary Figure S5: FOXA2 expression during early differentiation of HBECs in the ALI.** qRT-PCR analysis timeline for *FOXA2* expression during ALI differentiation over 72 hours. Data represents mean ± SEM and was analyzed by One way ANOVA with significance at *P < 0.05.
